# Functional connectome fingerprinting across six years of adolescence reveals a reproducible network hierarchy

**DOI:** 10.64898/2026.11.28.769900

**Authors:** Jacob McLees, Mengsen Zhang

## Abstract

Functional connectomes contain individually distinctive patterns of brain organization, but less is known about how these signatures persist across multiple stages of development. We examined longitudinal functional connectome fingerprinting across four developmental time points across six years using resting-state fMRI data from the Adolescent Brain Cognitive Development (ABCD) Study.

Primary analyses included 157 participants with Gordon-parcellated functional connectivity matrices available at all four visits. Whole-connectome fingerprinting identified individuals by correlating each participant’s connectivity pattern at one visit with all participants at another. Network-level analyses used 5-fold cross-validation, with edge reliability calculated only in training participants. The 100 most reliable edges from each network were then selected to match feature dimensionality across networks. Outcomes included identification accuracy, self-similarity, and identification margin. Self-similarity was defined as the correlation between the same individual’s FC patterns across two sessions. Identification margin was defined as the true-match correlation minus the strongest incorrect match. Quality-control analyses adjusted for motion, usable resting-state duration, and run availability. Whole-connectome identification remained high across 2-, 4-, and 6-year intervals, including approximately 85% mean bidirectional identification across the six-year comparison.

We found that FrontoParietal, Dorsal Attention, Ventral Attention, and Default Mode networks consistently showed the strongest identification accuracy and margins, whereas sensory and motor networks were weaker. Importantly, high self-similarity did not necessarily imply strong fingerprintability: the Visual network showed relatively high within-person self-similarity but weak identification margins because between-person similarity was also high. Longitudinal declines in identification accuracy differed across networks, whereas identification margin decreased significantly across all eight networks between two- and six-year intervals. Longitudinal session-pair effects remained significant after adjustment for measured data-quality covariates.

These findings show that person-specific functional connectivity signatures remain identifiable across a substantial period of adolescent development. However, individual distinctiveness is unevenly distributed across functional systems, with higher-order association and attentional-control networks carrying the strongest longitudinal fingerprints. More broadly, longitudinal fingerprintability reflects both within-person stability and separation from other individuals.

## Introduction

Resting-state functional connectivity (FC) captures coordinated activity between distributed brain regions and contains patterns that are sufficiently distinctive to identify individuals. Finn et al. (2015) first demonstrated that whole-brain FC profiles could identify the same individual across separate scans, introducing the idea of a functional connectome “fingerprint.” Much like a physical fingerprint, the approach relies on a pattern that is sufficiently characteristic of one individual to distinguish that person from others. Subsequent work has shown that these person-specific FC patterns can remain identifiable across months to years, suggesting that functional connectivity captures relatively stable features of individual brain organization (Horien et al. 2019).

The information supporting identification is not distributed uniformly across the brain. The original fingerprinting study identified the frontoparietal network as particularly distinctive, and subsequent studies have implicated frontoparietal, default-mode, dorsal-attention, and medial frontal systems in individual identification (Finn et al. 2015; Horien et al. 2019; Jalbrzikowski et al. 2020). However, direct comparisons among networks are complicated by differences in network size, because larger networks contain more connections and therefore more opportunities to capture individually distinctive features. Determining whether some functional systems are intrinsically more fingerprintable therefore requires comparisons that control the number of connectivity features contributed by each network.

Understanding this network organization is particularly important across development. Childhood and adolescence are characterized by continued refinement of large-scale functional systems, with higher-order association cortex showing especially prolonged maturation relative to primary sensory and motor systems (Dong et al. 2021; Sydnor et al. 2021). Association systems supporting executive and other higher-order cognitive functions continue to reorganize throughout adolescence, placing them among the latest-maturing components of cortical organization (Larsen and Luna 2018; Luo et al. 2024; Sydnor et al. 2023). This raises a broader developmental question: as functional brain organization changes over time, how much of an individual’s distinctive connectivity pattern is preserved?

Previous studies demonstrate that developmental connectome fingerprints can persist across meaningful periods of development, but the available longitudinal windows have generally involved fewer repeated assessments or shorter portions of development. Jalbrzikowski et al. (2020) examined individuals ages 12–30 using same-day scans and scans separated by approximately 12–18 months. Sato et al. (2021) examined children and adolescents over approximately three years, from ages 6–15 at baseline to 9–18 at follow-up. More recently, Xu et al. (2026) demonstrated functional fingerprinting across four years of childhood and early adolescence using a deep metric-learning approach. Together, these studies establish that person-specific FC information persists during development, but less is known about how fingerprints and their network organization are maintained across multiple repeated assessments spanning a longer portion of adolescence.

In the present study, we examined functional connectome fingerprinting across four longitudinal resting-state fMRI assessments spanning approximately six years of adolescence in the Adolescent Brain Cognitive Development dataset. We asked whether individual FC signatures remain identifiable across this extended developmental period and whether fingerprintability differs systematically across functional networks when network comparisons are matched for feature dimensionality. We also examined whether the observed network hierarchy relates to the cortical sensorimotor–association axis and whether longitudinal differences persist after accounting for motion and data quantity. We found that individual FC signatures remained highly identifiable across six years, that association and attentional-control networks carried the strongest longitudinal fingerprints, and that within-person stability alone was insufficient to explain network-level individual distinctiveness.

## Methods

### Participants and data source

Data were drawn from the Adolescent Brain Cognitive Development (ABCD) Study, a multisite longitudinal study of brain and behavioral development that enrolled approximately 11,880 children ages 9–10 years across 21 U.S. research sites and follows participants through adolescence and into young adulthood (Garavan et al. 2018). Neuroimaging assessments are collected approximately every two years. In the present study, the four imaging visits were denoted 00A, 02A, 04A, and 06A, corresponding to the baseline, 2-year, 4-year, and 6-year assessments, respectively (Figure 1A).

**Figure 1.**
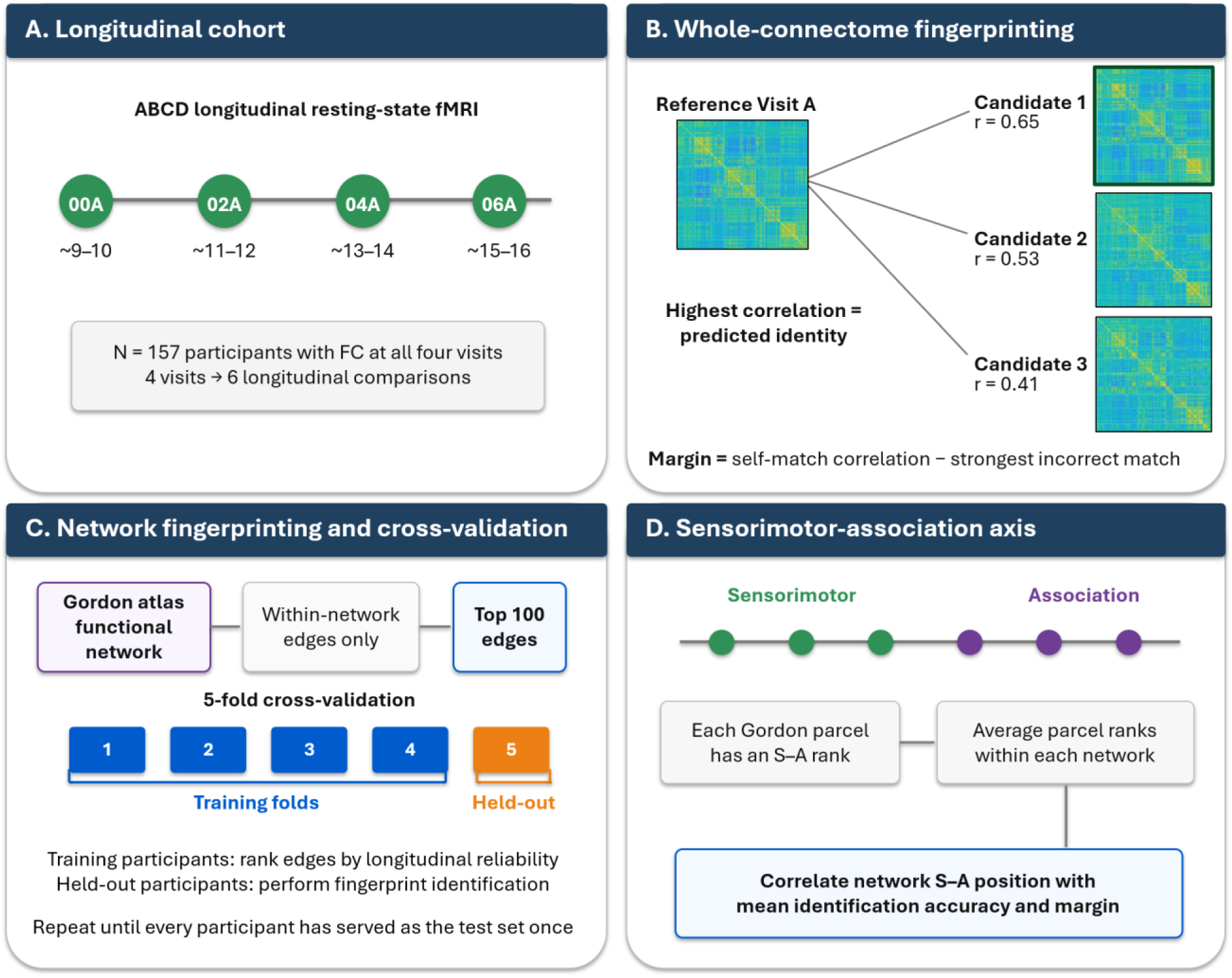
Longitudinal functional-connectome fingerprinting and analysis framework. (A) Longitudinal cohort and four imaging assessments spanning approximately six years of adolescence. (B) Whole-connectome fingerprinting procedure used to identify participants across visits. (C) Network-level fingerprinting with five-fold cross-validation and longitudinal-reliability feature selection. (D) Network-level sensorimotor–association (S–A) axis analysis relating cortical hierarchical position to fingerprintability.

Imaging derivatives were obtained from the ABCD-BIDS Community Collection (ABCC; Feczko et al. 2021), a community resource that provides standardized, preprocessed ABCD neuroimaging derivatives. The data available for this project consisted of a randomly selected subset of 304 participants from the larger ABCD cohort. Primary longitudinal analyses included the 157 participants from this subset who had session-level resting-state functional connectivity (FC) matrices available at all four imaging visits. Restricting the primary analysis to these participants ensured that the same identification candidate pool was used for every longitudinal comparison.

The ABCD Study obtained institutional review board approval, with written informed consent from parents or legal guardians and assent from participating children, as applicable. The present study involved secondary analysis of previously collected, de-identified neuroimaging derivatives and did not involve additional participant recruitment or data collection.

### Resting-state fMRI preprocessing and functional connectivity

Resting-state fMRI data were preprocessed by the ABCC rather than locally. The ABCC pipeline uses minimally preprocessed outputs generated with fMRIPrep, a standardized functional MRI preprocessing pipeline that performs coregistration, normalization, susceptibility-distortion correction, motion correction, brain extraction, and related preprocessing steps (Esteban et al. 2019), followed by XCP-D postprocessing.

The derivatives used here were generated with XCP-D v0.13.0 in ABCD mode, which included nuisance-signal regression, temporal band-pass filtering from 0.01 to 0.08 Hz, respiratory-informed filtering of motion estimates, and motion censoring at a framewise displacement threshold of 0.30 mm, along with generation of quality-control and functional-connectivity derivatives (Mehta et al. 2024).

At each imaging visit, resting-state fMRI data were acquired across multiple runs. Following postprocessing and motion censoring, usable data from the available runs were concatenated to generate visit-level derivatives, while run-specific derivatives were also retained. The ABCC therefore provided both connectivity estimates representing the available resting-state data from an imaging visit and connectivity matrices from individual resting-state runs.

Functional connectivity was calculated using the Gordon cortical parcellation (Gordon et al. 2016). Mean BOLD time series were extracted for each parcel, and Pearson correlations between parcel time series were used to generate FC matrices. The primary longitudinal analyses used session-level matrices calculated from the concatenated low-motion resting-state data available within each visit. Run-specific matrices were used in analyses of short-term run-to-run reliability and within-session fingerprinting. The Gordon atlas contained 333 cortical parcels. Across the 1,051 available session-level matrices, eight parcel positions contained missing values in one or more matrices (L_None_2, L_None_3, L_None_19, L_None_20, R_None_23, R_None_24, R_None_46, and R_None_47). These parcels were removed globally to maintain a consistent feature set across participants and visits rather than being imputed. The resulting matrices contained 325 parcels, corresponding to 52,650 unique off-diagonal FC edges.

### Whole-connectome fingerprinting

For each participant and visit, the upper triangle of the FC matrix was vectorized to produce a whole-connectome connectivity profile. Each vector was mean-centered across edges and normalized by its Euclidean norm. Similarity between two participants’ connectivity profiles was then calculated as the dot product of the normalized vectors, which is equivalent to the Pearson correlation between their FC profiles.

Fingerprinting was performed separately for each pair of visits. In the forward direction, each participant’s FC profile at session A was correlated with the FC profiles of all 157 participants at session B. The participant with the highest similarity was selected as the predicted identity (Figure 1B), and identification was considered correct when that participant was the same individual. The procedure was then reversed, comparing session B with session A. Forward and reverse accuracies were calculated separately, and their average was used as mean bidirectional identification accuracy.

Identification margin was calculated to quantify the strength of each identification rather than only whether it was correct. For each participant, margin was defined as the true self-match correlation minus the strongest correlation with an incorrect participant. Positive margins therefore indicated that the correct identity was more similar than every competing identity.

To characterize longitudinal stability separately from identification success, self-similarity was also calculated. Self-similarity was defined as the Pearson correlation between the same participant’s FC profiles at the two visits being compared. Between-person similarity was defined as the Pearson correlation between FC profiles from different participants across the two visits. These measures allowed us to distinguish within-person preservation of FC organization from the degree to which that organization was distinctive relative to other individuals.

The four imaging visits produced six longitudinal comparisons: three approximately 2-year comparisons (00A–02A, 02A–04A, and 04A–06A), two approximately 4-year comparisons (00A–04A and 02A–06A), and one approximately 6-year comparison (00A–06A).

To determine whether longitudinal identification accuracy exceeded chance, participant identity correspondence between visits was randomly permuted 10,000 times for each session pair while preserving the underlying FC similarity matrix. Mean bidirectional identification accuracy was recomputed for each permutation using the same randomized identity correspondence in both directions. One-sided permutation p-values were calculated using a plus-one correction and adjusted across the six session pairs using the Benjamini–Hochberg false discovery rate procedure.

To test whether whole-connectome fingerprinting performance differed as a function of elapsed interval, participant-level outcomes were averaged within the 2-, 4-, and 6-year comparison groups. For each participant, the three 2-year comparisons were averaged to obtain a single 2-year value, the two 4-year comparisons were averaged to obtain a single 4-year value, and the 00A–06A comparison provided the 6-year value. Differences across the three interval lengths were evaluated using a within-participant permutation test in which interval labels were randomly reassigned within participants 10,000 times. Follow-up pairwise comparisons between 2-, 4-, and 6-year intervals were evaluated using two-sided paired sign-flip permutation tests with 10,000 permutations. Participant-level bootstrap resampling with 20,000 iterations was used to obtain 95% confidence intervals for mean pairwise differences. Pairwise permutation p-values were corrected across the three interval comparisons within each outcome using the Benjamini–Hochberg false discovery rate procedure. These analyses were performed for identification accuracy, identification margin, and self-similarity.

Forward and reverse identification accuracies were compared within each longitudinal session pair using two-sided exact McNemar tests. Directional differences in identification margin were evaluated using two-sided paired sign-flip permutation tests with 10,000 permutations. Benjamini–Hochberg false discovery rate correction was applied across the six session pairs separately for each outcome.

### Network fingerprinting

To determine whether person-specific information differed across functional systems, fingerprinting was repeated using only edges connecting parcels within the same Gordon network. Analyses were restricted to networks containing enough within-network edges to support the primary dimension-matched analysis of 100 edges. Eight networks met this criterion: Auditory, CinguloOpercular, Default Mode, Dorsal Attention, FrontoParietal, somatomotor-hand, Ventral Attention, and Visual.

### Feature selection

Two complementary measures of edge reliability were used for feature selection.

Longitudinal reliability: For each within-network edge, reliability was calculated using only training participants. For a given longitudinal session pair, the FC value of that edge was collected across training participants at the first visit and again across the same participants at the second visit. Pearson correlation between these two vectors quantified whether individual differences in that edge were preserved over time. Thus, an edge received high longitudinal reliability when participants with higher connectivity values at one visit also tended to have higher connectivity values at the other visit, and participants with lower values showed a similar pattern. This edgewise measure differs from participant-level self-similarity, which correlates an individual’s entire connectivity profile across visits.

Run-to-run reliability: As an alternative feature-selection strategy, reliability was estimated using repeated resting-state runs within visits. For each edge, Pearson correlations of FC edge weights across training participants were calculated between available pairs of runs within the same visit. The resulting edge-wise reliability correlations were Fisher z-transformed and combined across available run comparisons using sample-size weighting. Edges with the highest run-to-run reliability therefore represented connections that reproducibly preserved individual differences over short timescales. This feature-selection procedure was independent of the longitudinal reliability criterion.

For both approaches, edges were ranked within each network according to reliability, and the highest-ranked edges were selected for fingerprinting.

### Cross-validation and dimension matching

Network fingerprinting was evaluated using 5-fold cross-validation (Figure 1C). Participants were divided into five folds. On each iteration, four folds were used as the training set and the remaining fold was held out for testing. Feature reliability was calculated and edges were selected using only the training participants. The selected edges were then fixed and used to fingerprint participants in the held-out test fold. This procedure was repeated five times so that every participant served as a held-out test participant once. Identification was restricted to participants within each held-out fold (31–32 participants), and network-level performance was aggregated across folds using test-fold sample-size weighting.

The primary network fingerprinting analysis was restricted to the balanced cohort of 157 participants. Feature-count sensitivity analyses, pairwise network permutation tests, and run-to-run reliability analyses instead used all participants with available FC matrices at both visits of each longitudinal comparison. Consequently, sample sizes and held-out identification candidate pools varied across session pairs in these analyses.

Because networks differed in their total number of available edges, equal numbers of selected features were used for every network. Sensitivity analyses evaluated 25, 50, 100, 150, and 200 edges per network. Identification performance generally improved as additional reliable edges were included and began to plateau near 100 edges, while the relative pattern of stronger and weaker networks was similar across feature counts (Supplementary Figure S1). Accordingly, 100 edges per network was selected as the primary dimension-matched analysis.

The primary network analysis used longitudinal-reliability feature selection. The same cross-validation framework was then repeated using run-to-run reliability-selected edges to determine whether differences in network fingerprintability were reproduced when features were defined by short-term reproducibility rather than longitudinal stability.

### Network permutation testing

To determine whether observed differences in fingerprinting performance between networks were larger than expected from random reassignment of their selected features, we conducted pairwise feature-pooling permutation tests.

For each pair of the eight eligible networks, the 100 longitudinal-reliability-selected edges from each network were pooled, yielding 200 features. Within each cross-validation fold, the pooled features were randomly repartitioned into two groups of 100 edges, and fingerprinting performance was recomputed in the same held-out participants. The difference between the two randomly constructed feature sets provided one value under the null hypothesis that the observed network difference did not depend on the original network assignment of those selected edges.

This procedure was repeated 10,000 times for each network pair and longitudinal session pair. Observed differences were tested separately for identification accuracy and identification margin. All 28 unique comparisons among the eight networks were evaluated within each of the six longitudinal session pairs. Permutation p-values were calculated from the proportion of null differences at least as extreme as the observed difference, and false discovery rate correction was applied across the 28 network comparisons within each session pair. The same permutation-testing procedure was repeated using edges selected by run-to-run reliability to assess whether network differences persisted under the alternative feature-selection criterion.

### Network-specific longitudinal changes in fingerprintability

To determine whether longitudinal changes in fingerprintability differed across functional networks, participant-level bidirectional identification accuracy and identification margin were averaged within the 2-, 4-, and 6-year interval categories for each network. Network-by-interval interactions were evaluated using exploratory permutation tests based on within-participant contrasts comparing four-year with two-year intervals and six-year with two-year intervals. Contrasts were centered across networks to isolate network-specific longitudinal changes, and the sum of squared mean centered contrasts was used as the test statistic. Null distributions were generated using 10,000 participant-level sign-flip permutations, preserving the relationships among network and interval contrasts within each participant. Permutation p-values were adjusted across the two outcomes using the Benjamini–Hochberg false discovery rate procedure.

Follow-up comparisons between interval categories within each network were evaluated using two-sided paired sign-flip permutation tests with 10,000 permutations. False discovery rate correction was applied separately for each outcome across the 24 comparisons comprising three interval contrasts for each of the eight networks.

### Network self-similarity and quality-control analyses

Network self-similarity was examined to determine how within-person FC stability varied across networks and longitudinal comparisons independently of identification accuracy. For each participant, network, and session pair, self-similarity was calculated using the Pearson correlation between that participant’s selected within-network FC profile across the two visits.

Because repeated measurements from the same participant are not statistically independent, self-similarity was analyzed using repeated-measures linear models with participant fixed effects. Including a separate participant term accounts for stable differences between individuals in their overall level of self-similarity. The network-level model included network, session pair, a network-by-session-pair interaction, and the quality-control covariates described below. Effects were evaluated using Type II ANOVA F-tests. The network term tested whether some systems were generally more stable than others, the session-pair term tested whether self-similarity differed across longitudinal comparisons, and the interaction tested whether longitudinal changes differed among networks.

To examine the distinction between within-person stability and individual distinctiveness, exploratory post hoc comparisons contrasted the Visual network with each of the seven other networks in self-similarity, mean between-person similarity, and strongest incorrect-match similarity. Participant-level measures were averaged across identification directions where applicable and across the six longitudinal session pairs. Differences were evaluated using two-sided paired sign-flip permutation tests with 10,000 permutations, with Benjamini–Hochberg false discovery rate correction across all 21 contrasts. Because participants within each held-out fold shared selected features and competing identification candidates, these exploratory tests were conditional on the fitted cross-validation framework and did not explicitly account for dependence among participants.

Because motion and the amount of usable resting-state data could influence both longitudinal self-similarity and identification margin, additional whole-connectome quality-control sensitivity analyses were conducted for both outcomes. Quality-control measures were extracted from ABCC-provided QC summaries and included framewise displacement (FD), usable resting-state duration, and the number of available resting-state runs.

QC summaries were evaluated at FD thresholds of 0.20 and 0.30 mm. For each threshold, frames exceeding the specified FD value were treated as censored for the purpose of calculating the amount of data that would remain under that definition. The two thresholds therefore served as sensitivity analyses of how the QC adjustment depended on the definition of high-motion data; they did not define separate participant groups.

For each longitudinal comparison, QC measures from the two contributing visits were combined into pair-level covariates representing motion and available data. Repeated-measures models of whole-connectome self-similarity and identification margin included participant fixed effects, session pair, pair-level mean FD, minimum usable scan duration, and minimum number of available runs as covariates. Type II ANOVA F-tests evaluated whether session-pair differences persisted after accounting for variation associated with data quality and quantity.

### Within-session run-to-run fingerprinting

Within-session fingerprinting was performed as a secondary analysis to determine whether short-term identifiability itself differed across developmental visits. The 157-participant complete longitudinal cohort was further restricted to participants with at least two run-specific FC matrices at each of the four imaging visits, yielding 137 participants.

At each visit, FC profiles from one resting-state run were fingerprinted against profiles from a second run using the same identification procedure as the longitudinal analysis. Forward and reverse accuracy, self-similarity, between-person similarity, and identification margin were calculated separately at 00A, 02A, 04A, and 06A.

To determine whether short-term fingerprintability changed across visits, each outcome was analyzed using a repeated-measures linear model with participant fixed effects and imaging visit as a categorical predictor. The visit effect tested whether within-session identification performance or stability differed across the four developmental assessments.

### Sensorimotor–association axis analysis

We examined whether networks positioned farther toward the association end of the cortical sensorimotor–association (S–A) axis exhibited stronger longitudinal fingerprintability (Figure 1D). The archetypal S–A axis was obtained from the publicly available PennLINC repository (https://github.com/PennLINC/S-A_ArchetypalAxis; Sydnor et al. 2021). Using the Gordon333-parcellated representation of the S–A axis (Luo et al. 2024), parcel-level values were ranked from 1 to 333, with higher ranks corresponding to more association-like cortical organization. Parcel correspondence between the S–A axis map and the ABCC Gordon parcellation was verified by comparing cortical surface vertex assignments in a representative ABCC CIFTI derivative, confirming identical parcel membership and ordering across all 333 parcels. Parcel-level ranks were then averaged within each of the eight networks included in the fingerprinting analysis. Mean network S–A rank was related to identification accuracy, identification margin, and self-similarity averaged across the six longitudinal session pairs.

To evaluate the directional hypothesis of a positive association, exact one-sided Spearman rank permutation tests were performed. All 40,320 possible permutations were evaluated to obtain the exact null distribution of the correlation coefficient. Benjamini–Hochberg false discovery rate correction was applied across the three outcomes.

## Results

### Whole-connectome fingerprints remain identifiable across six years of adolescence

Whole-connectome fingerprinting showed high longitudinal identification accuracy across all six session pairs in the balanced cohort of 157 participants. Mean bidirectional identification accuracy was 90.7% across the three 2-year comparisons, 85.7% across the two 4-year comparisons, and 85.0% across the 6-year comparison. Identification accuracy significantly exceeded chance (1/157, approximately 0.64%) for all six session pairs (all FDR q < .001). Thus, individual functional connectivity patterns remained sufficiently distinctive to identify participants even across the longest developmental interval examined.

Mean identification accuracy decreased across the 2-, 4-, and 6-year interval categories; however, accuracy also varied among individual session pairs with the same temporal separation. Among the three 2-year comparisons, mean bidirectional accuracy was 86.0% for 00A–02A, 92.7% for 02A–04A, and 93.3% for 04A–06A; among the two 4-year comparisons, accuracy was 81.8% for 00A–04A and 89.5% for 02A–06A (Figure 2A). Across the six longitudinal comparisons, mean self-similarity ranged from .592 to .647, whereas mean between-person similarity ranged from .411 to .438. Mean identification margins were positive in all comparisons, ranging from .072 to .106, indicating that the true within-person match generally exceeded the strongest incorrect match (Figure 2B).

**Figure 2.**
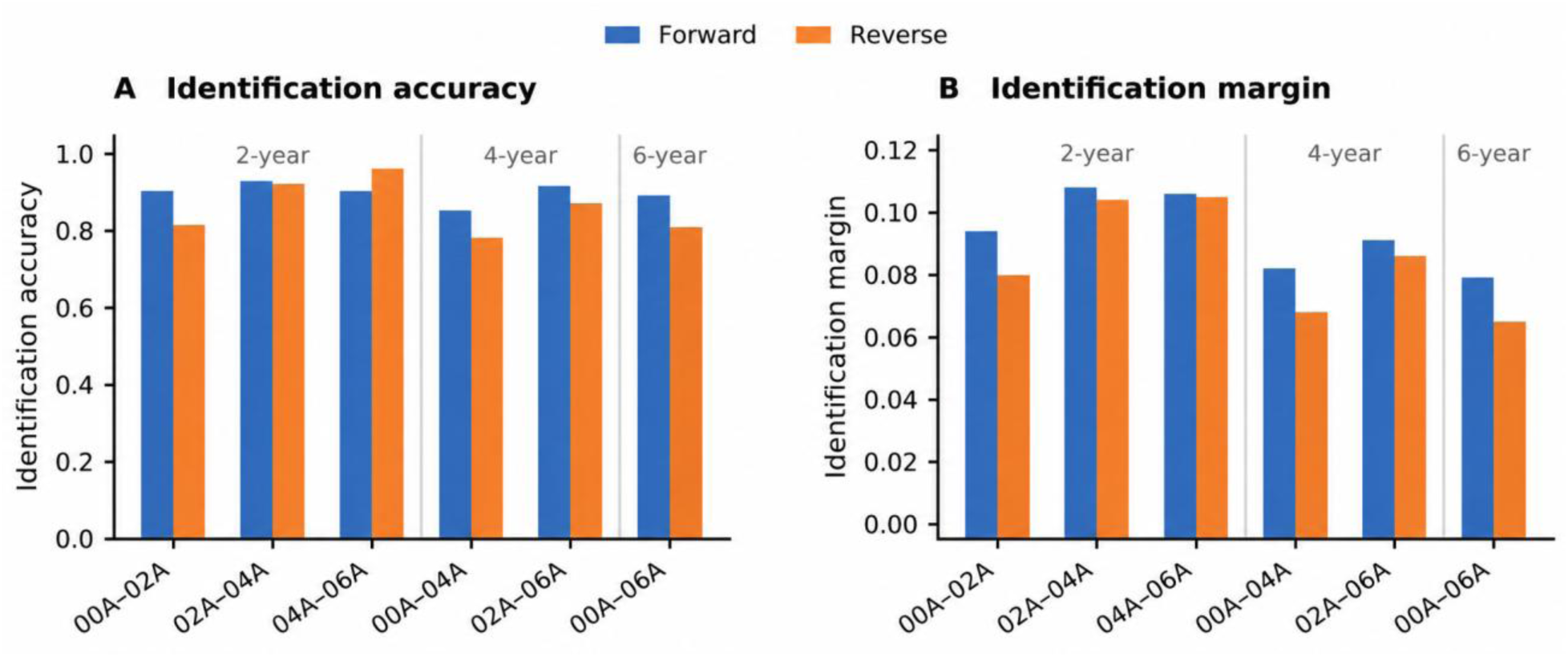
Whole-connectome functional-connectivity fingerprints remain identifiable across adolescence. Whole-connectome fingerprinting performance across six longitudinal session pairs. (A) Forward and reverse identification accuracy. (B) Forward and reverse identification margin, defined as the correlation with the correct longitudinal match minus the strongest incorrect match.

When longitudinal comparisons were grouped according to elapsed interval, whole-connectome identification accuracy differed significantly across 2-, 4-, and 6-year separations (within-subject permutation p = .0025). Accuracy was significantly higher for 2-year than for 4-year comparisons (mean difference = .050, 95% bootstrap CI [.024, .076], FDR q = .0006) and for 2-year than for 6-year comparisons (mean difference = .056, 95% CI [.017, .097], q = .0097), whereas 4- and 6-year accuracy did not differ (q = .796).

Identification margin showed a clearer graded decrease with increasing interval length, declining from .099 at 2 years to .082 at 4 years and .072 at 6 years (within-subject permutation p < .001). Margins were significantly larger for 2-year than 4-year comparisons (mean difference = .018, 95% CI [.013, .023], FDR q < .001), for 2-year than 6-year comparisons (mean difference = .027, 95% CI [.019, .036], q < .001), and for 4-year than 6-year comparisons (mean difference = .010, 95% CI [.002, .017], q = .013). Thus, although identification accuracy remained high across longer developmental intervals, the separation between the correct longitudinal match and the strongest incorrect match progressively decreased as the interval between assessments increased (Figure 2B).

Forward and reverse identification accuracy did not differ significantly for any longitudinal session pair after FDR correction (all q ≥ .053). However, forward identification margins were significantly larger than reverse margins for all three comparisons involving the baseline visit: 00A–02A (q = .026), 00A–04A (q = .026), and 00A–06A (q = .032). No significant directional differences in margin were detected for the remaining comparisons (Figure 2).

### Self-similarity differs across longitudinal session pairs

Within-person FC self-similarity differed significantly across the 2-, 4-, and 6-year interval categories. For each participant and longitudinal comparison, self-similarity was calculated as the Pearson correlation between that participant’s whole-connectome FC profiles across the two visits. These participant-level correlation values were then averaged within the 2-, 4-, and 6-year interval categories for the interval-level analysis.

Mean self-similarity decreased from .629 across 2-year intervals to .609 across 4-year intervals and .592 across the 6-year interval (within-subject permutation p < .001). Self-similarity was significantly greater for 2-year than for 4-year comparisons (mean difference = .019, 95% bootstrap CI [.014, .025], FDR q < .001), for 2-year than for 6-year comparisons (mean difference = .037, 95% CI [.026, .048], q < .001), and for 4-year than for 6-year comparisons (mean difference = .018, 95% CI [.009, .027], q < .001).

Together, these results indicate a graded reduction in longitudinal FC self-similarity as the interval between assessments increased.

### Network fingerprintability shows a consistent hierarchy across analyses

Fingerprinting performance differed substantially across functional networks. Averaged across the six longitudinal comparisons, identification accuracy was highest in the FrontoParietal and Dorsal Attention networks (both .925), followed by Ventral Attention (.916) and Default Mode (.909). CinguloOpercular showed intermediate accuracy (.844), whereas somatomotor-hand (.748), Auditory (.645), and Visual (.614) networks showed lower accuracy (Figure 3A). A similar pattern was observed for identification margin, which was largest in FrontoParietal (.219), Dorsal Attention (.214), Ventral Attention (.188), and Default Mode (.174), intermediate in CinguloOpercular (.128), and smaller in somatomotor-hand (.067), Auditory (.031), and Visual (.019) networks (Figure 3B).

**Figure 3.**
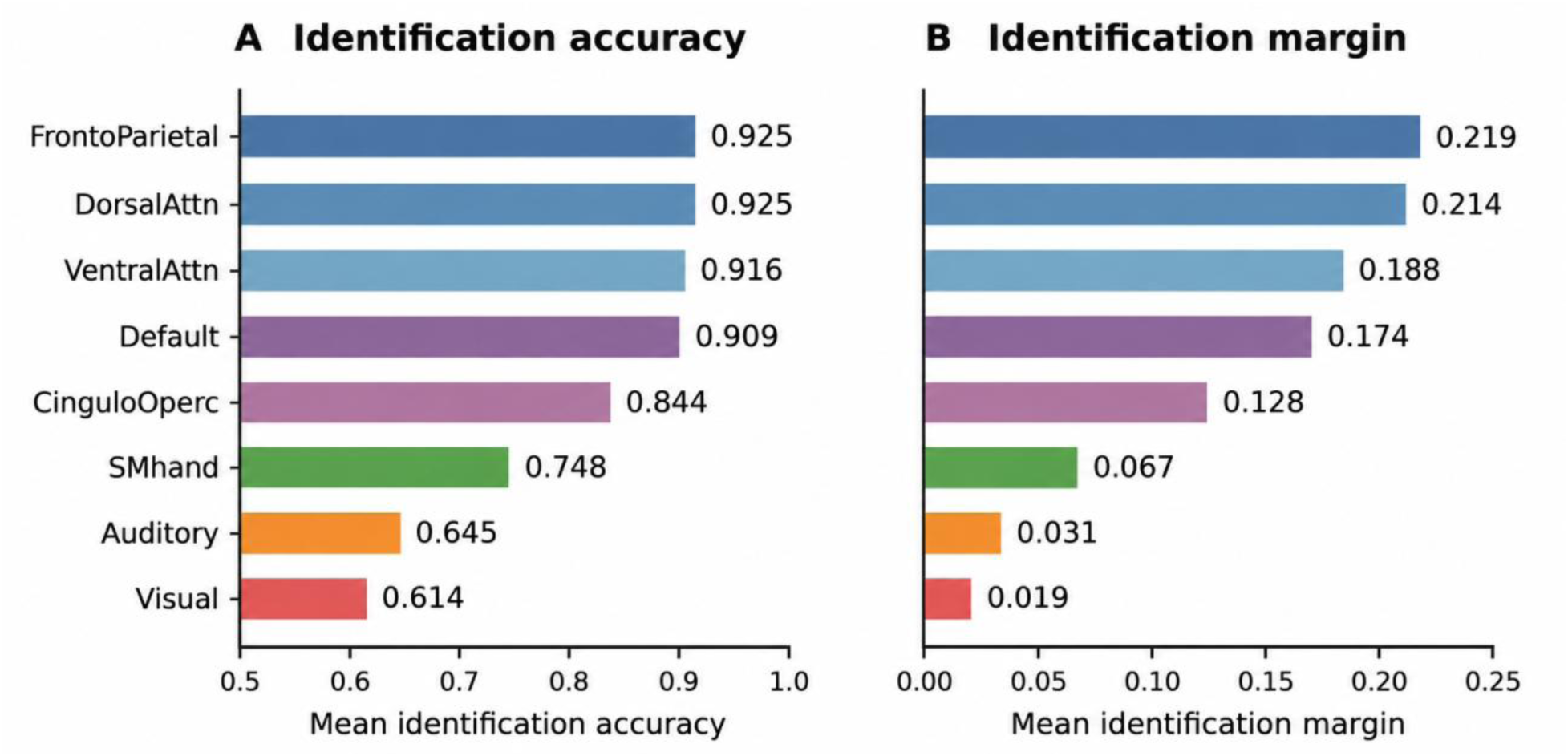
Functional networks show a consistent hierarchy of fingerprintability. Mean network-level fingerprinting performance averaged across longitudinal comparisons. (A) Identification accuracy and (B) identification margin were highest in FrontoParietal, Dorsal Attention, Ventral Attention, and Default Mode networks, whereas sensorimotor and sensory networks showed lower fingerprintability. Networks were evaluated using an equal number of longitudinally reliable edges (k = 100) selected within a cross-validation framework, allowing direct comparison of fingerprinting performance across systems. Complementary pairwise permutation-test results obtained using pairwise-matched cohorts are provided in Supplementary Tables S1–S2.

Pairwise permutation testing in the pairwise-matched cohorts provided complementary statistical support for these network differences. Across the six longitudinal comparisons, 20–24 of the 28 possible network pairs differed significantly in identification accuracy, and 25–26 of 28 differed significantly in identification margin after FDR correction (Supplementary Tables S1– S2).

The few nonsignificant margin contrasts primarily involved networks with similar levels of fingerprintability, including Dorsal Attention versus FrontoParietal, Default Mode versus Ventral Attention, and Auditory versus Visual or somatomotor-hand. Together with the preserved ordering across all six longitudinal comparisons (Figure 4), these results indicate that individual distinctiveness is not distributed uniformly across functional systems: higher-order association and attentional-control networks carry more person-specific longitudinal connectivity information than sensory and motor systems.

**Figure 4.**
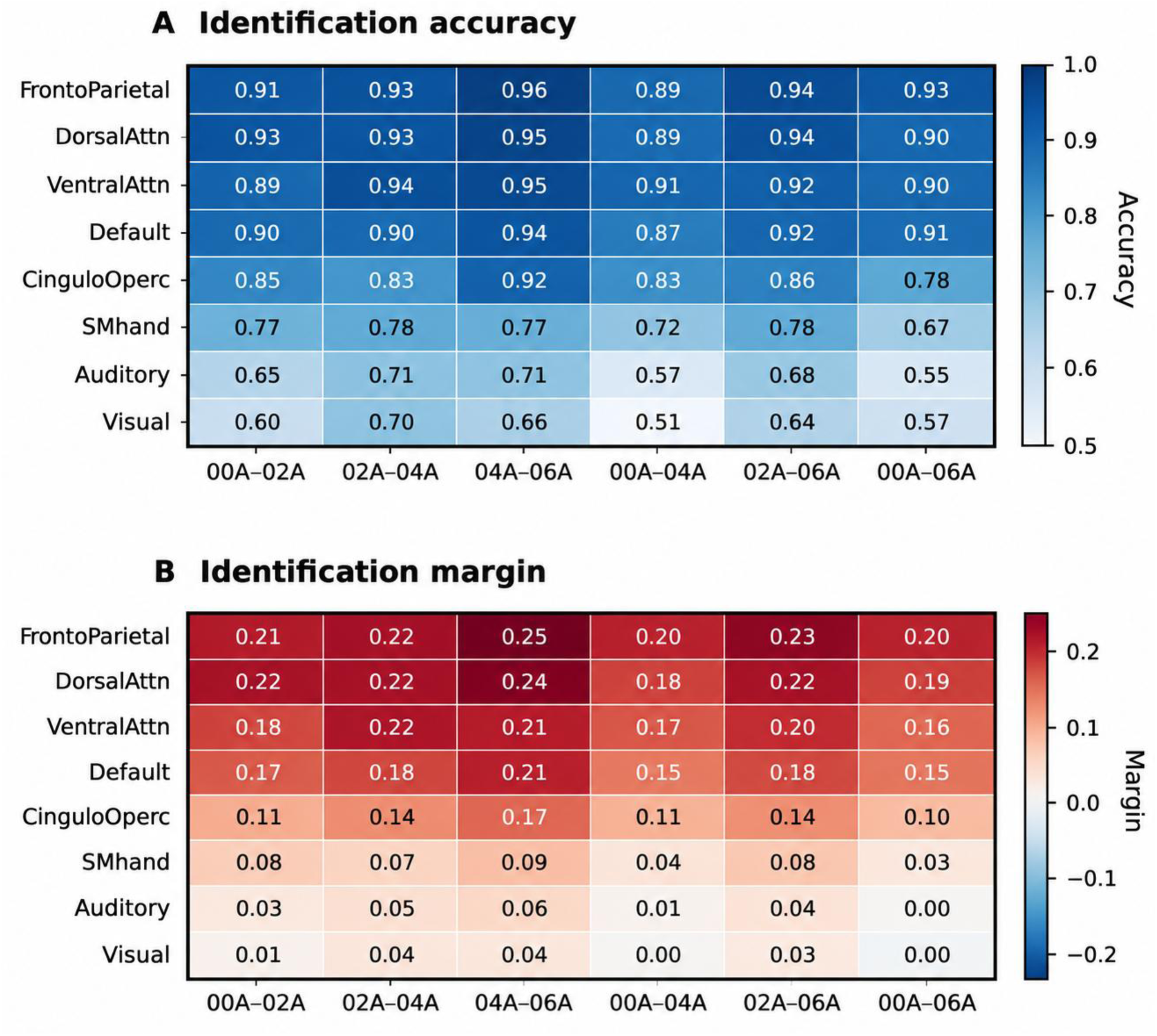
The network hierarchy of fingerprintability is preserved across developmental intervals. Network-level identification performance across each of the six longitudinal session pairs. (A) Identification accuracy and (B) identification margin are shown for eight functional networks. Higher-order association and attentional-control networks consistently demonstrated greater fingerprintability than sensory and motor networks across 2-, 4-, and 6-year comparisons, indicating that the network hierarchy of individual distinctiveness was broadly preserved across developmental intervals.

### Longitudinal declines in identification accuracy differ across networks

To determine whether longitudinal declines in fingerprintability differed across networks, we examined the interaction between functional network and longitudinal interval for identification accuracy and margin (Figure 5). Exploratory permutation tests revealed a significant network-by-interval interaction for identification accuracy (p = 0.0012, q = 0.0024), but not for identification margin (p = 0.326, q = 0.326). Between two- and six-year intervals, identification accuracy declined significantly in the Auditory (69.1% to 54.8%, q = 0.0024), CinguloOpercular (86.4% to 78.3%, q = 0.0204), and Somatomotor-hand (77.4% to 67.2%, q = 0.0326) networks. In contrast, FrontoParietal identification accuracy remained high (93.1% to 92.7%, q = 0.929). Despite this variation in identification accuracy, identification margin declined significantly across all eight networks between two- and six-year intervals (all q < 0.021), including the FrontoParietal network. Thus, high identification accuracy could be maintained despite reductions in individual distinctiveness.

**Figure 5.**
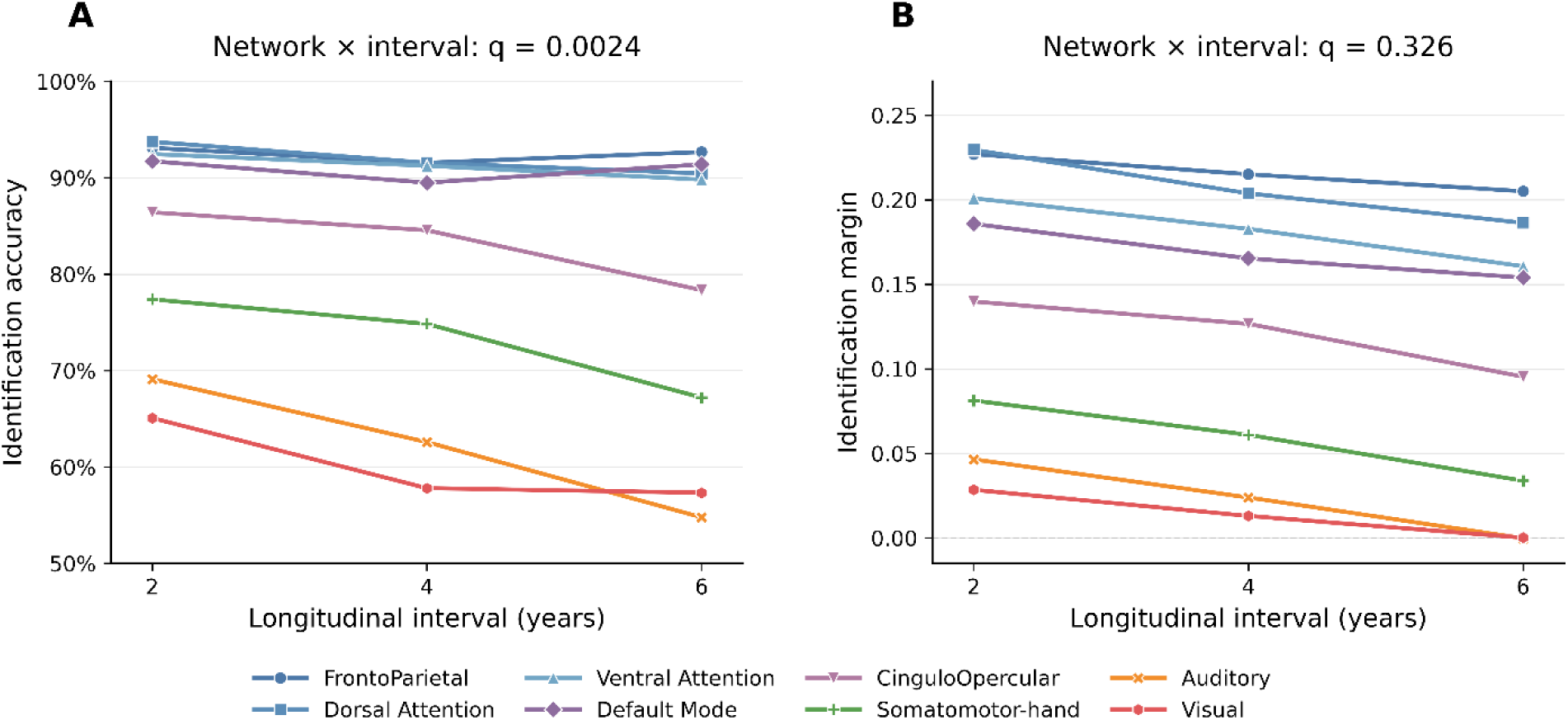
Network-specific changes in fingerprintability across longitudinal intervals. Mean bidirectional identification accuracy (A) and identification margin (B) across two-, four-, and six-year intervals for eight functional networks using 100 reliability-selected within-network edges and five-fold cross-validation (N = 157). FDR-adjusted q-values for the exploratory network-by-interval interaction tests are shown above each panel.

### Network hierarchy is robust to feature dimensionality

Because functional networks differ substantially in the number of available connections, we tested whether the observed hierarchy depended on the number of selected features. Network fingerprinting was repeated using the top 25, 50, 100, 150, and 200 longitudinally reliable edges selected within each training fold. Identification margin generally increased with the number of selected edges and began to plateau near 100 edges, while the relative ordering of networks remained similar across feature counts (Supplementary Figure S1). Based on this performance plateau and the stability of the network ordering, 100 edges per network were used for the primary dimension-matched analyses.

### Longitudinal self-similarity and individual distinctiveness differ across functional networks

Network-level self-similarity differed significantly across functional networks after adjustment for motion, usable scan duration, and run availability (0.30 mm FD threshold: F(7, 7329) = 160.003, p < .001). The session-pair effect was also significant (F(5, 7329) = 6.976, p < .001), whereas the network-by-session-pair interaction was not significant (F(35, 7329) = 1.040, p = .404). These results were consistent at the 0.20 mm FD threshold, with significant network and session-pair effects (both p < .001) and no significant interaction (p = .404).

Despite relatively high mean self-similarity (.719), the Visual network exhibited the smallest mean identification margin (.019). Exploratory pairwise comparisons showed that Visual self-similarity was significantly greater than that of Auditory, somatomotor-hand, and CinguloOpercular networks (all FDR q < .003). However, the Visual network exhibited greater mean between-person similarity (.463) and strongest incorrect-match similarity (.701) than every other network (all FDR q < .001). These results illustrate that high within-person stability can coexist with weak individual distinctiveness.

### Whole-connectome session-pair effects persist after adjustment for data quality

Session-pair effects remained significant for both self-similarity and identification margin after accounting for mean framewise displacement, minimum usable resting-state duration, and minimum number of available runs. These effects were reproduced using QC summaries defined at both the 0.20 and 0.30 mm FD thresholds (all p < .001; Supplementary Table S5). Some QC covariates were themselves significantly associated with fingerprinting outcomes, indicating that data quality contributed to variation in performance but did not fully account for the observed longitudinal differences.

### No significant visit effects on within-session fingerprintability

Among the 137 participants with at least two resting-state runs at all four visits, mean bidirectional within-session identification accuracy ranged from 78.8% to 82.1%, mean self-similarity ranged from .418 to .429, and mean identification margin ranged from .048 to .057. Repeated-measures analyses detected no significant visit effects for identification accuracy (p = .799), self-similarity (p = .440), or identification margin (p = .345; Supplementary Table S3).

### A common network hierarchy emerges across longitudinal and same-day FC reliability

To test whether the observed network hierarchy depended on the specific reliability criterion used for feature selection, we repeated the analysis using within-session run-to-run reliability. Edge reliability was estimated from repeated resting-state runs in training participants, and the 100 most reproducible edges within each network were used to fingerprint held-out participants across longitudinal sessions.

The same broad network ordering was observed when features were selected using run-to-run reliability. Mean bidirectional identification accuracy was greatest in FrontoParietal (.927), Dorsal Attention (.921), Default Mode (.907), and Ventral Attention (.906), whereas somatomotor-hand (.663), Auditory (.615), and Visual (.608) showed lower accuracy.

Identification margin showed a similar pattern, with larger margins in FrontoParietal (.216), Dorsal Attention (.214), Default Mode (.178), and Ventral Attention (.174) than in somatomotor-hand (.033), Auditory (.023), and Visual (.014); CinguloOpercular showed intermediate performance (accuracy = .838; margin = .115).

Pairwise permutation testing supported these network differences under the run-to-run feature-selection criterion. Across the six longitudinal comparisons, 19–23 of the 28 possible network pairs differed significantly in identification accuracy (23, 23, 19, 21, 23, and 19 pairs, respectively), and 24–26 of 28 differed significantly in identification margin (25, 24, 25, 26, 24, and 24 pairs, respectively) after FDR correction. The few nonsignificant contrasts primarily involved networks with similar levels of fingerprintability, including Dorsal Attention versus FrontoParietal, Default Mode versus Ventral Attention, and contrasts among Auditory, Visual, and somatomotor-hand networks.

Thus, the concentration of person-specific information in higher-order association and attentional-control systems was evident whether informative edges were defined by stability across years or reproducibility across runs within a session. This convergence indicates that the observed network hierarchy was not dependent on a single feature-selection criterion.

### Network fingerprintability shows a positive trend along the S–A axis

Mean network S–A rank was positively correlated with both mean identification accuracy and mean identification margin across the eight networks (ρ = .690, one-sided exact p = .0347 for both measures; Figure 6A–B). A positive correlation was also observed for mean self-similarity (ρ = .619, one-sided exact p = .0575; Supplementary Table S4). However, none of these associations reached statistical significance after FDR correction (all q > .05). These results provide preliminary evidence that longitudinal fingerprintability may relate to cortical hierarchical position.

**Figure 6.**
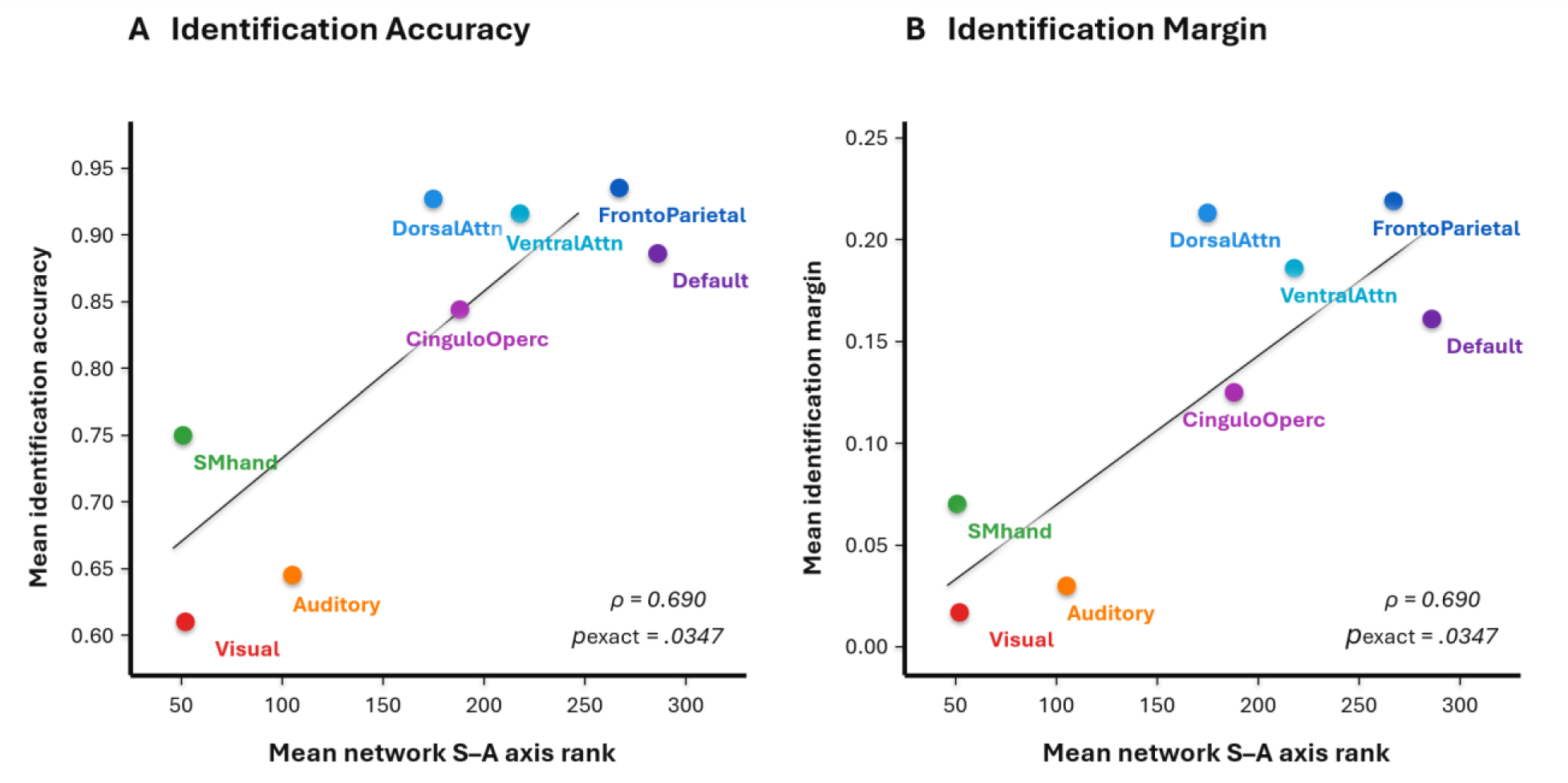
Relationship between network fingerprintability and the sensorimotor–association axis. Mean network position along the cortical sensorimotor–association (S–A) axis in relation to (A) mean identification accuracy and (B) mean identification margin. Each point represents one functional network. Both outcomes showed positive Spearman correlations (ρ = .690, one-sided exact uncorrected p = .0347), although neither reached statistical significance after FDR correction. Regression lines are shown for visualization.

## Discussion

The persistence of functional connectome fingerprints across six years of adolescence demonstrates that developmental reorganization can coexist with preserved individual distinctiveness. This distinctiveness was distributed nonuniformly across functional systems, with higher-order association and attentional-control networks consistently supporting stronger identification than sensory and motor networks. Importantly, the dissociation between self-similarity and fingerprintability indicates that temporal stability alone is insufficient to explain individual distinctiveness. Together, these findings emphasize the importance of considering within-person preservation and between-person separation when characterizing individual functional brain organization across development.

### Longitudinal persistence of functional connectome fingerprints

Previous studies have established that individual FC signatures remain identifiable across separate scans and intervals ranging from months to several years (Finn et al. 2015; Horien et al. 2019). Developmental studies have extended this evidence across childhood and adolescence (Jalbrzikowski et al. 2020; Sato et al. 2021; Xu et al. 2026). The present study extends this work by examining the persistence of individual FC signatures across four repeated assessments spanning approximately six years of adolescence.

Persistent identifiability should not be interpreted as an absence of developmental change. Rather, sufficient person-specific organization is preserved despite changes in functional connectivity. This distinction is particularly relevant during adolescence, when higher-order association systems undergo prolonged maturation (Sydnor et al. 2021). The persistence of individual signatures throughout this period suggests that developmental reorganization need not eliminate the features that distinguish individual connectomes.

### Longitudinal changes in functional connectivity organization

The reduction in self-similarity and identification margin across longer intervals suggests that individual FC signatures gradually change while retaining sufficient individual distinctiveness for identification. This interpretation is consistent with evidence that functional connectome fingerprints become less readily identifiable across longer developmental intervals (Jalbrzikowski et al. 2020).

Shan et al. (2022) examined connectome uniqueness using the ratio of within-person similarity to the strongest between-person similarity, a measure conceptually related to the identification margin used here. They demonstrated that whole-brain uniqueness was already evident in early adolescence. The present findings extend this evidence by demonstrating that individual distinctiveness persists across substantially longer developmental intervals, despite reductions in both temporal stability and separation between individuals.

### Fingerprintability follows a reproducible network hierarchy

The concentration of person-specific information in association and attentional-control networks is consistent with previous fingerprinting studies. Finn et al. (2015) and Horien et al. (2019) identified frontoparietal and medial frontal systems as particularly informative for individual identification. Developmental studies have similarly implicated frontoparietal, default mode, and dorsal attention networks in preserving individual distinctiveness (Jalbrzikowski et al. 2020; Sato et al. 2021).

The present study extends these findings by demonstrating that this organizational pattern persists across multiple stages of adolescence when networks are compared using equal numbers of connectivity features. Matching feature dimensionality reduces the possibility that larger networks appear more fingerprintable simply because more connections contribute to identification. The persistence of the association-network advantage across developmental intervals and feature-selection strategies suggests that these systems are particularly informative for characterizing individual functional brain organization over time.

The differential decline in identification accuracy across networks further suggests that functional systems vary in their ability to preserve individual identifiability over longer intervals. Networks with larger identification margins may tolerate reductions in individual distinctiveness without substantial losses in identification accuracy. The preservation of high identification accuracy in the FrontoParietal network despite a significant reduction in margin is consistent with this interpretation. Thus, the persistence of the network hierarchy does not imply that individual distinctiveness remains unchanged within each network.

Shan et al. (2022) also reported that cingulo-opercular uniqueness increased longitudinally during adolescence. In contrast, we observed reductions in CinguloOpercular identification accuracy and margin across longer longitudinal intervals. These findings are not necessarily contradictory, as Shan et al. examined developmental changes in uniqueness across fixed four-month intervals, whereas the present study examined the persistence of individual distinctiveness across intervals of increasing duration. A network may therefore become more individually distinctive over short timescales as it matures while exhibiting reduced identifiability across longer intervals.

### Temporal stability and individual distinctiveness are not equivalent

A stable connectivity pattern is not necessarily an individually distinctive one. Whereas self-similarity captures the preservation of FC organization within an individual, fingerprintability additionally depends on how that organization differs from others. This distinction is closely related to differential identifiability, which contrasts within-person and between-person similarity (Amico and Goñi 2018).

The Visual network illustrates why these properties should be considered separately. A connectivity pattern that is consistently expressed across individuals may remain stable over time while providing relatively little information about individual identity. This interpretation is consistent with previous evidence that highly reproducible connections need not contribute strongly to individual discrimination (Horien et al. 2019).

More broadly, evaluating longitudinal FC organization through self-similarity alone may obscure important differences in individual distinctiveness. Identification margin provides a complementary measure by evaluating within-person preservation relative to the strongest competing identity.

### Robustness across reliability definitions and feature sets

Longitudinal and run-to-run reliability capture different properties of functional connectivity: the preservation of individual differences across years and their reproducibility across repeated measurements within a visit. The agreement between these feature-selection approaches suggests that the network hierarchy does not depend on defining informative connections solely by their longitudinal stability. This interpretation is consistent with previous evidence of reliable and individually informative connectivity within association cortex (Tozzi et al. 2020).

The relative consistency of network fingerprintability across feature dimensionalities further reduces the likelihood that the observed hierarchy resulted from a particular feature-selection threshold. Although these sensitivity analyses do not constitute independent replication, they demonstrate that the broad network hierarchy is not specific to a single analytical choice.

### Influence of data quality on longitudinal fingerprintability

Head motion and data quantity are particularly important considerations in developmental resting-state fMRI because motion-related artifacts can systematically alter functional connectivity estimates and confound developmental interpretations (Power et al. 2012; Van Dijk, Sabuncu, and Buckner 2012).

Although data-quality measures were associated with whole-connectome fingerprinting outcomes, adjustment for these factors did not eliminate longitudinal session-pair effects. This suggests that measured differences in motion and data quantity alone are insufficient to explain the observed longitudinal variation. Nevertheless, residual measurement confounds cannot be excluded, and longitudinal differences should not be attributed exclusively to developmental changes in functional brain organization.

### Short-term fingerprintability across adolescence

The absence of significant visit effects in within-session fingerprintability suggests that short-term identifiability may be relatively preserved across adolescence. However, the absence of significant differences does not establish that short-term fingerprintability remains unchanged throughout development.

The lower identification accuracy obtained from individual runs compared with session-level FC estimates should be interpreted in light of differences in sampling duration. Longer resting-state acquisitions generally yield more reliable connectivity estimates by reducing measurement variability (Birn et al. 2013; Noble, Scheinost, and Constable 2019). Consequently, the difference between run-level and session-level fingerprintability may reflect differences in measurement reliability rather than greater preservation of individual distinctiveness across years than within a single visit.

### Relationship with the sensorimotor–association axis

The positive correlations between network fingerprintability and position along the cortical sensorimotor–association axis suggest a possible relationship between individual distinctiveness and cortical hierarchical organization. This pattern is consistent with evidence that cortical maturation and functional connectivity development follow a sensorimotor-to-association hierarchy, with association cortex exhibiting particularly prolonged developmental trajectories (Sydnor et al. 2021, 2023).

Although the observed associations did not survive multiple-comparison correction, they raise the possibility that systems undergoing prolonged developmental specialization may also preserve particularly distinctive individual functional organization. Given the limited number of network-level observations, finer-grained regional and edge-level analyses are needed to determine whether this relationship extends beyond the network level.

### Limitations

Several limitations should be considered. First, restricting longitudinal analyses to participants with usable FC matrices at all four visits ensured a consistent identification candidate pool but may have introduced selection bias. Analyses requiring multiple usable resting-state runs imposed an additional selection criterion, further limiting generalizability to the broader ABCD cohort.

Second, network-level findings depend on the Gordon parcellation and may differ under alternative parcellation schemes. Dimension matching controlled the number of selected features but not the number of candidate edges available for feature selection. Networks containing insufficient within-network edges were also excluded from the analysis. Furthermore, because network fingerprinting was performed within held-out folds, network-level and whole-connectome identification accuracies are not directly comparable due to differences in candidate-pool size.

Third, participants shared identification candidates and, within cross-validation folds, selected connectivity features. This introduces statistical dependencies that were not explicitly accounted for in participant-level permutation tests. Participant fixed-effects models also account for stable individual differences without necessarily capturing all residual dependencies among repeated observations.

Finally, developmental stage, elapsed time, and visit-specific factors cannot be completely disentangled within the present longitudinal design. Although quality-control analyses accounted for measured motion and data quantity, residual measurement confounds remain possible. The sensorimotor–association axis analysis was additionally limited by the small number of network-level observations. Future studies using independent cohorts, alternative parcellations, and finer-grained regional analyses will be important for assessing the generalizability of the observed network hierarchy.

### Broader implications

For longitudinal individual-differences research, a useful neuroimaging marker need not remain unchanged over time. Instead, it must preserve sufficient information about individual differences despite developmental reorganization. Functional connectome fingerprinting provides a framework for examining this balance between shared brain organization and individual variation across the lifespan (St-Onge et al. 2023).

The concentration of individual distinctiveness in association and attentional-control systems suggests that these networks may be particularly informative for characterizing individual developmental trajectories. Future research could examine whether the preservation and reorganization of person-specific connectivity patterns relate to individual differences in cognitive and behavioral development.

## Conclusion

Individual functional connectome fingerprints remain highly identifiable across approximately six years of adolescence despite ongoing developmental reorganization. Individual distinctiveness is distributed unevenly across functional systems, with association and attentional-control networks consistently supporting the strongest longitudinal fingerprints across feature dimensionalities and reliability definitions. Longitudinal differences in whole-connectome fingerprinting measures also persisted after accounting for measured data-quality covariates. More broadly, these findings demonstrate that longitudinal fingerprintability depends not simply on how stable a connectivity pattern remains within an individual, but on how well that pattern remains distinguishable from those of other individuals.

## Acknowledgments

Data used in the preparation of this article were obtained from the Adolescent Brain Cognitive Development™ (ABCD) Study (https://abcdstudy.org/), held in the NIH Brain Development Cohorts Data Sharing Platform (https://www.nbdc-datahub.org/). This is a multisite, longitudinal study designed to recruit more than 10,000 children aged 9–10 and follow them over 10 years into early adulthood.

The ABCD Study® is supported by the National Institutes of Health and additional federal partners under award numbers: U01DA041048, U01DA050989, U01DA051016, U01DA041022, U01DA051018, U01DA051037, U01DA050987, U01DA041174, U01DA041106, U01DA041117, U01DA041028, U01DA041134, U01DA050988, U01DA051039, U01DA041156, U01DA041025, U01DA041120, U01DA051038, U01DA041148, U01DA041093, U01DA041089, U24DA041123, U24DA041147.

A full list of supporters is available at https://abcdstudy.org/federal-partners.html.

ABCD Consortium investigators designed and implemented the study and/or provided data but did not necessarily participate in the analysis or writing of this report. This manuscript reflects the views of the authors and may not reflect the opinions or views of the NIH or ABCD Consortium investigators.

The authors thank the ABCD Study participants and their families, as well as the developers of the ABCD-BIDS Community Collection (ABCC), for making this research possible.

## Data and code availability

The neuroimaging data analyzed in this study were obtained from the ABCD-BIDS Community Collection (ABCC). Access to the underlying ABCD Study data is subject to the applicable data-use agreements and access requirements of the NIH Brain Development Cohorts Data Sharing Platform (https://www.nbdc-datahub.org/).

Custom Python scripts were developed for functional connectome fingerprinting, reliability-based feature selection, statistical analyses, and figure generation. Analysis code will be made available upon publication.

## Author contributions

Jacob McLees developed the analysis pipeline, performed the computational and statistical analyses, generated the figures, interpreted the results, and drafted the manuscript. Mengsen Zhang supervised the research, contributed to study design and interpretation, and reviewed and edited the manuscript. Both authors contributed to the development of the research and manuscript.

