## Supplementary Figures and Tables for "Functional connectome fingerprinting across six years of adolescence reveals a reproducible network hierarchy"

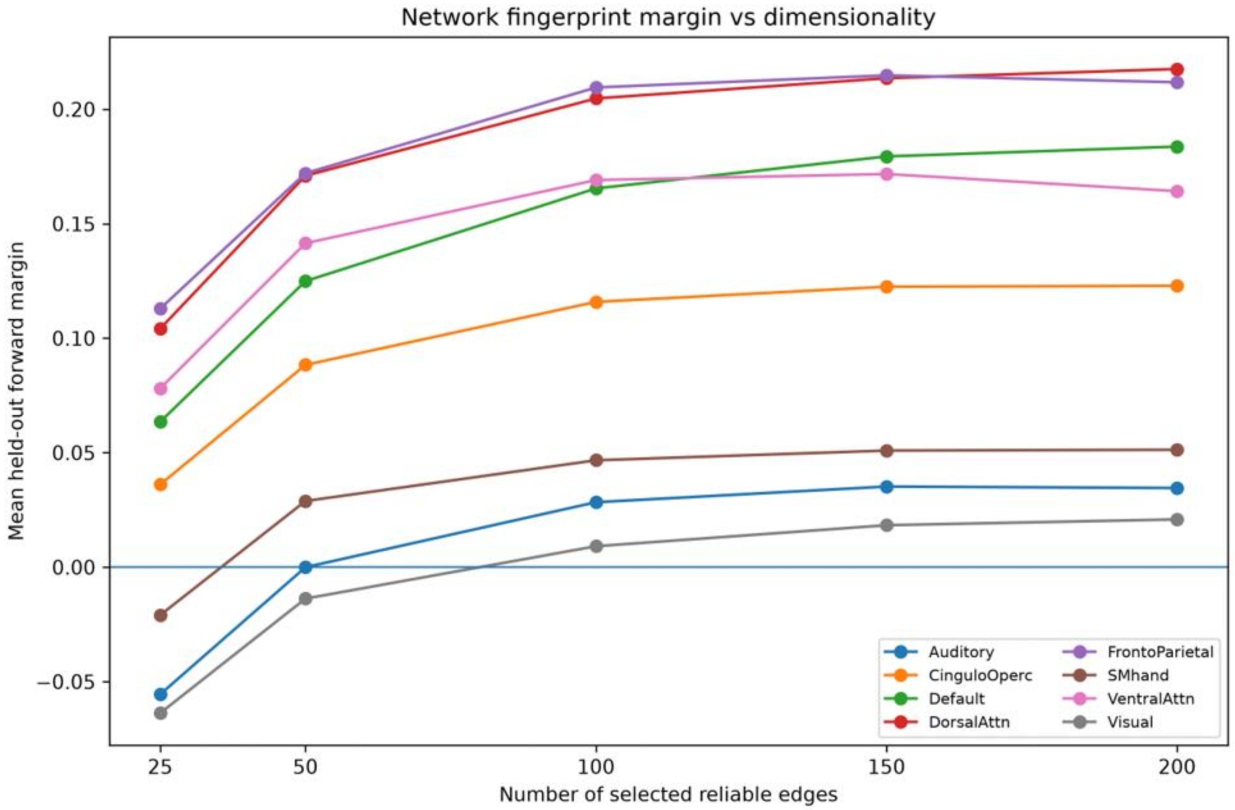


**Supplementary Figure S1. Network fingerprint margin across feature dimensionality.** Mean held-out forward identification margin as a function of the number of selected longitudinally reliable edges. Identification margin was defined as the similarity of the correct same-subject match minus the similarity of the strongest incorrect-subject match, with larger positive values indicating greater individual distinctiveness. Default, Dorsal Attention, FrontoParietal, and Ventral Attention networks showed the largest margins, with diminishing improvements beyond approximately 100 selected edges.

### Supplementary Table S1. Pairwise network permutation tests for identification margin using longitudinal-reliability-selected edges.

| Longitudinal comparison | Significant after FDR | Nonsignificant network comparisons |
| --- | --- | --- |
| 00A–02A | 25/28 | Auditory–Visual ($q=.0665$); DorsalAttn–FrontoParietal ($q=.2544$); Default–VentralAttn ($q=.6059$) |
| 02A–04A | 26/28 | DorsalAttn–FrontoParietal ($q=.7525$); Auditory–SMhand ($q=.8135$) |
| 04A–06A | 25/28 | DorsalAttn–FrontoParietal ($q=.1529$); Default– |

| | | |
|---|---|---|
| | | VentralAttn (q=.7009); Auditory–SMhand (q=.7501) |
| 00A–04A | 26/28 | Auditory–Visual (q=.0953); Default–VentralAttn (q=.1013) |
| 02A–06A | 25/28 | Auditory–Visual (q=.4954); DorsalAttn–FrontoParietal (q=.5648); Default–VentralAttn (q=.7166) |
| 00A–06A | 25/28 | DorsalAttn–FrontoParietal (q=.0552); Auditory–Visual (q=.8658); Default–VentralAttn (q=.8658) |

### Supplementary Table S2. Number of significant pairwise network comparisons after FDR correction using longitudinal-reliability-selected edges.

| Comparison | Accuracy | Margin |
|---|---|---|
| 00A–02A | 23/28 | 25/28 |
| 02A–04A | 24/28 | 26/28 |
| 04A–06A | 20/28 | 25/28 |
| 00A–04A | 23/28 | 26/28 |
| 02A–06A | 24/28 | 25/28 |
| 00A–06A | 23/28 | 25/28 |

### Supplementary Table S3. Within-session fingerprinting across visits

| Visit | Approximate age | N | Mean bidirectional accuracy | Mean self-similarity | Mean between-person similarity | Mean identification margin |
|---|---|---:|---:|---:|---:|---:|
| 00A | 9–10 | 137 | 0.7883 | 0.4179 | 0.2596 | 0.0477 |
| 02A | 11–12 | 137 | 0.7993 | 0.4271 | 0.2615 | 0.0570 |
| 04A | 13–14 | 137 | 0.8139 | 0.4292 | 0.2636 | 0.0508 |
| 06A | 15–16 | 137 | 0.8212 | 0.4281 | 0.2622 | 0.0566 |

### Repeated-measures visit effects

| Outcome | F | df | p |
|---|---:|---:|---:|
| Identification accuracy | 0.336 | 3, 408 | .799 |

| | | | |
|---|---:|---:|---:|
| Self-similarity | 0.902 | 3, 408 | .440 |
| Identification margin | 1.109 | 3, 408 | .345 |

### Supplementary Table S4. Network S–A position and mean fingerprinting performance

| Network | S–A rank (mean ± SD) | Identification accuracy (mean ± SD) | Identification margin (mean ± SD) |
|---|---|---|---|
| SMhand | 47.000 ± 31.388 | 0.748 ± 0.044 | 0.067 ± 0.023 |
| Visual | 52.718 ± 39.756 | 0.614 ± 0.067 | 0.019 ± 0.019 |
| Auditory | 105.042 ± 36.856 | 0.645 ± 0.070 | 0.031 ± 0.024 |
| DorsalAttn | 175.031 ± 60.911 | 0.925 ± 0.021 | 0.214 ± 0.024 |
| CinguloOperc | 187.275 ± 51.788 | 0.844 ± 0.044 | 0.128 ± 0.026 |
| VentralAttn | 218.261 ± 56.089 | 0.916 ± 0.023 | 0.188 ± 0.023 |
| FrontoParietal | 266.750 ± 49.564 | 0.925 ± 0.024 | 0.219 ± 0.018 |
| Default | 284.366 ± 43.118 | 0.909 ± 0.024 | 0.174 ± 0.022 |

### Overall S–A associations

| Fingerprinting measure | Spearman $\rho$ | Exact one-sided $p$ | FDR $q$ |
|---|---:|---:|---:|
| Mean identification accuracy | 0.690 | .0347 | .0521 |
| Mean identification margin | 0.690 | .0347 | .0521 |
| Mean self-similarity | 0.619 | .0575 | .0575 |

Supplementary Table S5. F-tests of session-pair and quality-control covariate effects on longitudinal self-similarity and identification margin at FD thresholds of 0.20 and 0.30 mm.

| FD threshold | Outcome | Predictor | F | p |
| --- | --- | --- | --- | --- |
| 0.20 mm | Self-similarity | Session pair | 5.911 | $2.25 \times 10^{-5}$ |
| | | Mean FD | 3.733 | .0537 |
| | | Minimum usable minutes | 3.014 | .0829 |
| | | Minimum runs | 13.304 | .000282 |
| 0.20 mm | Identification margin | Session pair | 7.488 | $7.09 \times 10^{-7}$ |
| | | Mean FD | 1.667 | .1971 |
| | | Minimum usable minutes | 1.172 | .2794 |
| | | Minimum runs | 10.181 | .00148 |
| 0.30 mm | Self-similarity | Session pair | 6.046 | $1.68 \times 10^{-5}$ |
| | | Mean FD | 4.337 | .0376 |
| | | Minimum usable minutes | 4.521 | .0338 |
| | | Minimum runs | 0.422 | .5164 |

| | | | | |
|---|---|---|---|---|
| 0.30 mm | Identification margin | Session pair | 7.572 | $5.89 \times 10^{-7}$ |
| | | Mean FD | 1.200 | .2738 |
| | | Minimum usable minutes | 2.977 | .0849 |
| | | Minimum runs | 0.238 | .6261 |

Note: Degrees of freedom were (5, 777) for session-pair effects and (1, 777) for QC covariates.
